# CCL3 Therapy Boosts Immunotherapy Efficacy Against Glioma through Increased Systemic T-cell Numbers

**DOI:** 10.64898/2026.12.04.771430

**Authors:** Kelly M. Hotchkiss, Eugene Cho, Mrinaj Janampalli, Sarah L. Cook, Daniel Wilkinson, Steven Shen, Eliese Moelker, Kirit Singh, Dahlia Halabi, Pamela Norberg, Gary E. Archer, Smita Nair, Katayoun Ayasoufi, Mustafa Khasraw, Michael Gunn, Peter E. Fecci, Kristen Batich, John H. Sampson

## Abstract

**Background:** Glioblastoma has a median overall survival of less than 21 months and remains resistant to immunotherapy. Dendritic cell (DC) vaccines have shown some promise but ultimately fail due to limited migration and widespread immune suppression in brain tumor patients. Chemokines (e.g., CCL3) play crucial roles in immune cell migration and function and may serve as a safe adjuvant able to enhance immunotherapy efficacy.

**Methods:** We evaluated the effect of CCL3 on bone marrow-derived DC (BMDC) vaccine migration using *in vitro* transwell assays toward the chemokine CCL19, and *in vivo* tracking of DsRed BMDC vaccines to draining lymph nodes following local (intradermal) or systemic (intravenous) CCL3 administration in C57Bl/6 mice. BMDCs from CCR5^-/-^ mice were used to confirm the CCL3-CCR5 mechanistic axis. Antigen-specific T cell responses were quantified by tetramer staining and intracellular cytokine staining after OVA-loaded BMDC vaccination. Systemic immunosuppression and T cell sequestration were assessed in CT2A and SMA560 orthotopic glioma models by measuring spleen weight and T cell counts in bone marrow, blood, and brain across single- and multi-dose CCL3 regimens (days 7, 14, and 21 post-tumor implantation). Survival was evaluated in CT2A, SMA560, and GL261-OVA glioma models with CCL3 given as monotherapy or combined with BMDC vaccination, anti-PD-1, or a 4-1BB agonist.

**Results:** CCL3 increased BMDC vaccine migration to lymph nodes by 200% *in vitro* and 250% *in vivo*, an effect ablated in CCR5^-/-^ mice. CCL3 also increased vaccine-specific CD8^+^ T cells 3-fold. In tumor-bearing mice, CCL3 reversed hallmarks of glioma-induced immunosuppression, doubling spleen size, reducing bone marrow T cell sequestration by 50%, and increasing T cells in blood and brain by over 200%, with or without a DC vaccine. While CCL3 monotherapy did not extend survival, it licensed efficacy of otherwise-unsuccessful immunotherapies: combination with BMDC vaccine produced 38-43% long-term survival, and combination with 4-1BB agonist produced 60-90% survival.

**Conclusions:** CCL3 is a promising adjuvant that enhances the efficacy of otherwise ineffective immunotherapies in preclinical glioma models.

## INTRODUCTION

Glioblastoma, the most common malignant primary brain tumor(1), remains uniformly fatal with a median overall survival (OS) of <21 months(2–6). Currently FDA approved treatments are not only ineffective but severely limited by non-specific toxicity. In contrast, immunotherapy is precise, and substantial evidence suggests that immune cells can control solid tumors, such as melanoma, in mice and humans(7–9). Glioblastoma remains one of the most aggressive and lethal forms of brain cancer, characterized by rapid progression, infiltrative nature, and resistance to conventional therapies. Dendritic cell (DC) vaccination, in particular, has garnered attention due to its ability to induce robust anti-tumor immune responses by priming T cells against tumor-specific antigens(10). Failures in vaccine(11) (NCT01814813) and also immune checkpoint inhibitors in the recurrent (12) or adjuvant settings in glioblastoma(13, 14) suggest there are still significant barriers to the successful implementation of immunotherapies like DC vaccination in glioblastoma.

DC vaccine-based clinical trials from our group(15–17), have suggested that preconditioning the vaccine site with the potent recall response antigen tetanus-diphtheria (Td) improved survival in patients with glioblastoma. Enhanced survival from Td-preconditioning proved dependent on DC migration to vaccine draining lymph nodes, which was associated with elevated systemic CCL3 levels. Interestingly, the administration of CCL3 alone appears sufficient to elicit DC vaccine migration to draining lymph nodes, at levels similar to those achieved with Td-preconditioning without the need for prior exposure to the toxin.

As mediators of trafficking of numerous immune cell subsets, chemokines like CCL3 are key players in immune activation during inflammation. CCL3 (also known as MIP-1α) binds the receptors CCR1, CCR5, and to a lesser extent CCR4, and is potently chemotactic for immature DCs and monocytes. CCL3 recruits these cells into the blood and to sites of peripheral inflammation(18). CCL3 also coordinates the development of adaptive immunity. The CCL3-CCR5 axis enhances anti-tumor immunity by activating pathways for DC migration, T cell activation and cytokine production, collectively promoting immune cell recruitment and tumor clearance. Endogenous DCs secrete CCL3 during priming of T cells within the lymph node (LN)(19) to recruit CD8^+^ T cells to the DC:CD4^+^ T cell interface. *In vitro* studies have shown CCL3 treatment of cultures to promote a functional Th1/Tc1 bias(20, 21).

Finally, we and others have also previously demonstrated that both mice and humans with intracranial (IC) tumors exhibit severe local and systemic immunosuppression(22–25). IC tumors from a variety of histologies elicit severe T cell lymphopenia, atrophy of lymphoid organs, and T cell sequestration in the bone marrow (BM)(25, 26). To date, active forms of immunotherapy against IC tumors have been hampered by the lack of available T cells circulating in these patients to serve as the necessary effector arm. A necessary component to developing effective anti-tumor strategies within the central nervous system (CNS) will therefore include understanding and addressing this tumor-instigated immune dysfunction. Studies have suggested that the entire T cell effector arm is not actually absent, but often simply displaced(26). Moreover, our work reveals that CCL3 injections can overcome the classical features of sequestration, providing an enhanced substrate for immunotherapy to generate antigen-specific anti-tumor immune responses. No other approaches currently exist to address this profound cause of immunosuppression in these patients. Finally, sequestration of immune cells including T cells and DCs has also been seen in models of other CNS illnesses like stroke, viral infection, and encephalitis(26, 27) so these data may have importance beyond the field of immunotherapy.

In this study we investigated the interplay between CCL3, DC vaccination, and the immune system—a dynamic interaction with implications for anti-tumor immune responses and the role of this chemokine in immune cell trafficking. We specifically aimed to understand the role of CCL3 in DC vaccine migration and function, both *in vitro* and *in vivo*, to understand the influence of CCL3 on DC migration, T cell activation, and overall anti-tumor immunity within the tumor microenvironment of glioblastoma. We find that CCL3 can directly increase DC vaccine migration to lymph node and subsequent T cell activation, maintain peripheral lymphoid organ size and T cell counts, and improve anti-tumor efficacy. We show that CCL3 is sufficient to enhance DC vaccine migration and that this effect is dependent on CCR5. This may lead to eradication of orthotopic glioma when paired with immunotherapy. Overall, we identify CCL3 as a promising adjuvant to immunotherapies, like DC vaccination, where efficacy may be limited by immune dysfunction induced by intracranial tumors.

## RESULTS

### CCL3 treatment *in vitro* increases DC vaccine migration to draining lymph node and is dependent on the CCL3-CCR5 axis

A key factor in the success of DC vaccine treatment is the ability of the cells to migrate to the vaccine draining lymph node (VDLN). To test the effect of CCL3 on bone marrow–derived dendritic cells (BMDC) vaccine migration, we first designed an *in vitro* transwell assay. Here we plated BMDC vaccines into the top chamber of a transwell plate with a chemoattractant (CCL19) in the bottom chamber to draw cells through the membrane (Fig. 1A). CCL19 is the ligand for the CCR7 chemokine receptors, which is classically secreted by cells within the LN to recruit cells from the periphery. To understand how CCL3 impacts BMDC vaccine migration we treated the BMDCs with either CCL3 or saline as control prior to adding them to the top chamber. Cells were allowed to migrate for six hours (Fig. 1A). 100% of BMDCs treated with CCL3 migrated through the transwell towards CCL19 compared to 72% of BMDCs treated with saline (Fig. 1B and C). This suggested an enhanced LN homing phenotype.

**Fig. 1:**
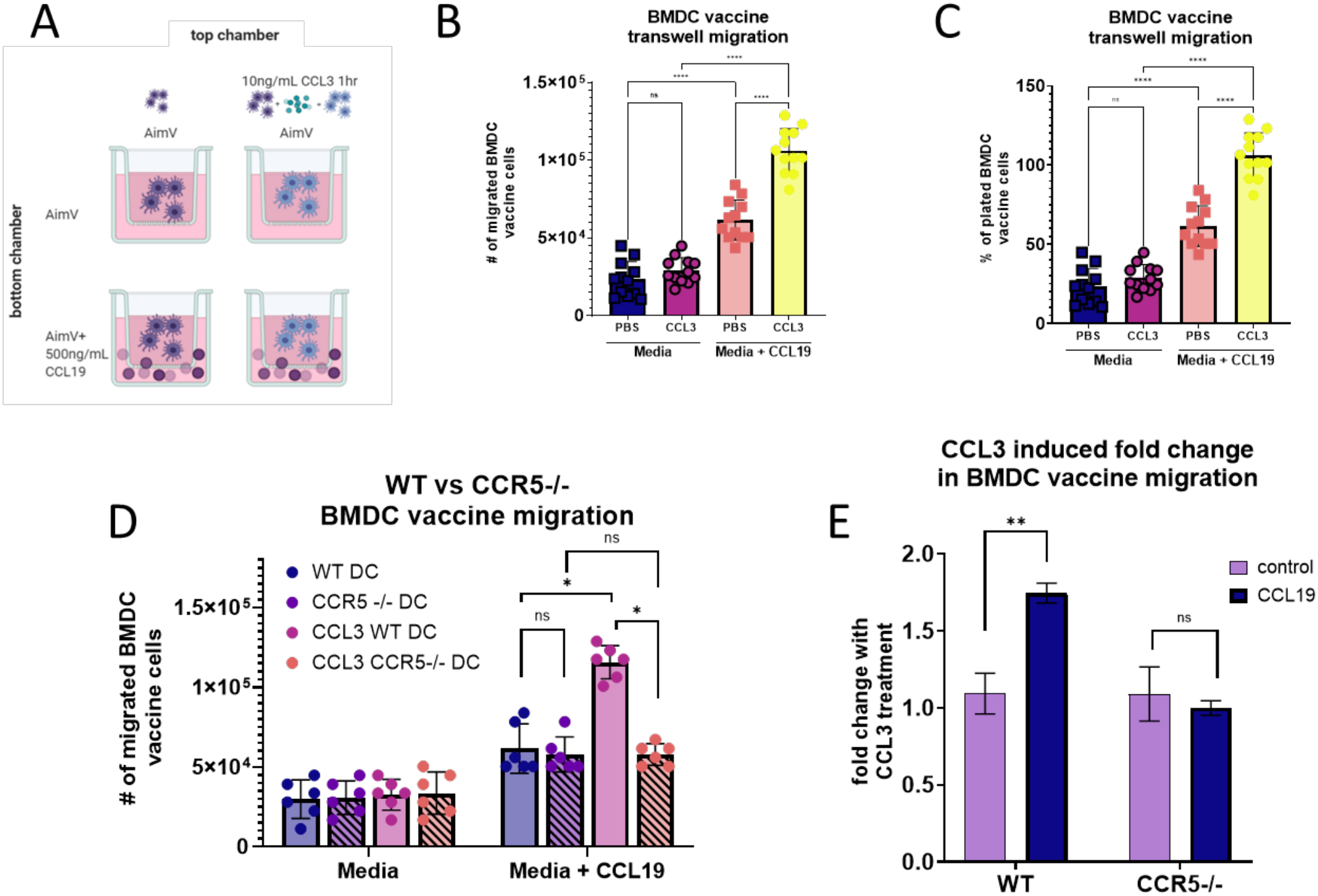
CCL3 treatment of DC vaccine increases migration toward CCL19 in CCR5 dependent manner. A) Transwell migration assay though 5µm membrane with 100,000 BMDC vaccine or CCL3 treated BMDC vaccine in top chamber and AimV media or AimV media with 500ng/mL CCL19 in bottom. Bar graphs showing data from two pooled *in vitro* experiments quantifying the B) number of BMDC vaccine migrate from top to bottom of transwell **** p< 0.0001 and C) percent of BMDC vaccine added to top well migrated **** p<0.0001. Data shown from 2 independent experiments with n=6 D) Bar graph of data from two combined *in vitro* experiments comparing migration of WT and CCR5^-/-^ BMDC vaccines following CCL3 or saline treated * p <0.05, E) Fold change of CCL3 treated over saline treatment of WT and CCR5^-/-^ BMDC vaccine migration *in vitro*. unpaired t-test ** p=0.0012. Combined data from 2 independent experiments with n=3.

The potential CCL3 induced changes in BMDC vaccines were characterized using flow cytometry and bulkRNA sequencing (Fig. S1A and B). Flow analysis of DC vaccine maturation markers (CD11c, CD80, CD86 or MHCII) did not reveal significant changes between saline and CCL3 treated BMDCs in three separate vaccine preparations. Bulk RNA analysis revealed a down regulation of chemokine receptor and ligand genes (Ccr5, Ccr2, Ccl2, Ccl12, Ccl7, Ccr1, Ccl24 and Ccl9) and upregulated migratory and inflammatory receptors and ligand (Ccr7, Ccl5, and Cxcr4) in BMDCs treated with 20ng per one million cells for one hour. These changes support the improved migratory potential of BMDCs to VDLNs seen in the transwell migration assay. These data specifically highlight alterations in CCR5 and CCR7 receptor changes following CCL3 treatment. As CCR5 is a known receptor for CCL3(18) and CCR7 is known to be downregulated following interaction with its ligand, CCL19, we aimed to test if CCR5 was necessary for CCL3 induced changes in BMDC vaccine migration. BMDC vaccines were from CCR5^-/-^ mice to eliminate CCL3-CCR5 interactions. CCR5 deficiency reduced CCL3-treated BMDC migration back to untreated WT BMDC vaccine migration levels (Fig. 1D). Overall migration of CCL3 treated WT BMDCs toward CCL19 was approximately 1.75 fold change over PBS treated BMDCs. CCR5^-/-^ BMDCs migrated at similar rates to both media alone and media with CCL19 following CCL3 treatment (Fig. 1E). These studies highlighted the role of CCL3-CCR5 interaction in improved BMDC vaccine migration to lymph nodes.

Thus far we have demonstrated that CCL3 treatment during BMDC *ex vivo* culture significantly improves migration toward CCL19 *in vitro*. We next sought to determine the extent to which CCL3 improves DC migration into the VDLNs following vaccinations in mice. To track migration of BMDCs *in vivo* we generated vaccines from DsRed mice which constitutively express DsRed fluorescence in all cells. BMDC vaccines from DsRed mice were treated with 20ng/mL or 100ng/mL of CCL3 for 1 or 18 hours prior to intradermal (ID) vaccination in the left and right groin of C57Bl/6 mice. Inguinal VDLNs were harvested 48hrs post vaccination and the number of DsRed^+^CD11c^+^ cells quantified by flow cytometry. BMDC vaccines exposed to all dosing regimens of CCL3 were found within the VDLN at 3 times the numbers of those treated with saline (Fig. 2A and B) and at similar levels to those previously seen with Td-preconditioning strategies (Fig. S1C). The increased migration of CCL3 treated BMDC vaccines was specific and localized to the administered side and did not change contralateral vaccine migration (Fig. S1D and E). Similar to the *in vitro* transwell assay, when a BMDC vaccine is generated from CCR5^-/-^ cells the increased migration seen with CCL3 exposure is abrogated (Fig. 2C and D). These data demonstrate the ability of CCL3 to act directly on BMDC vaccines to improve migration to the LN.

**Fig. 2:**
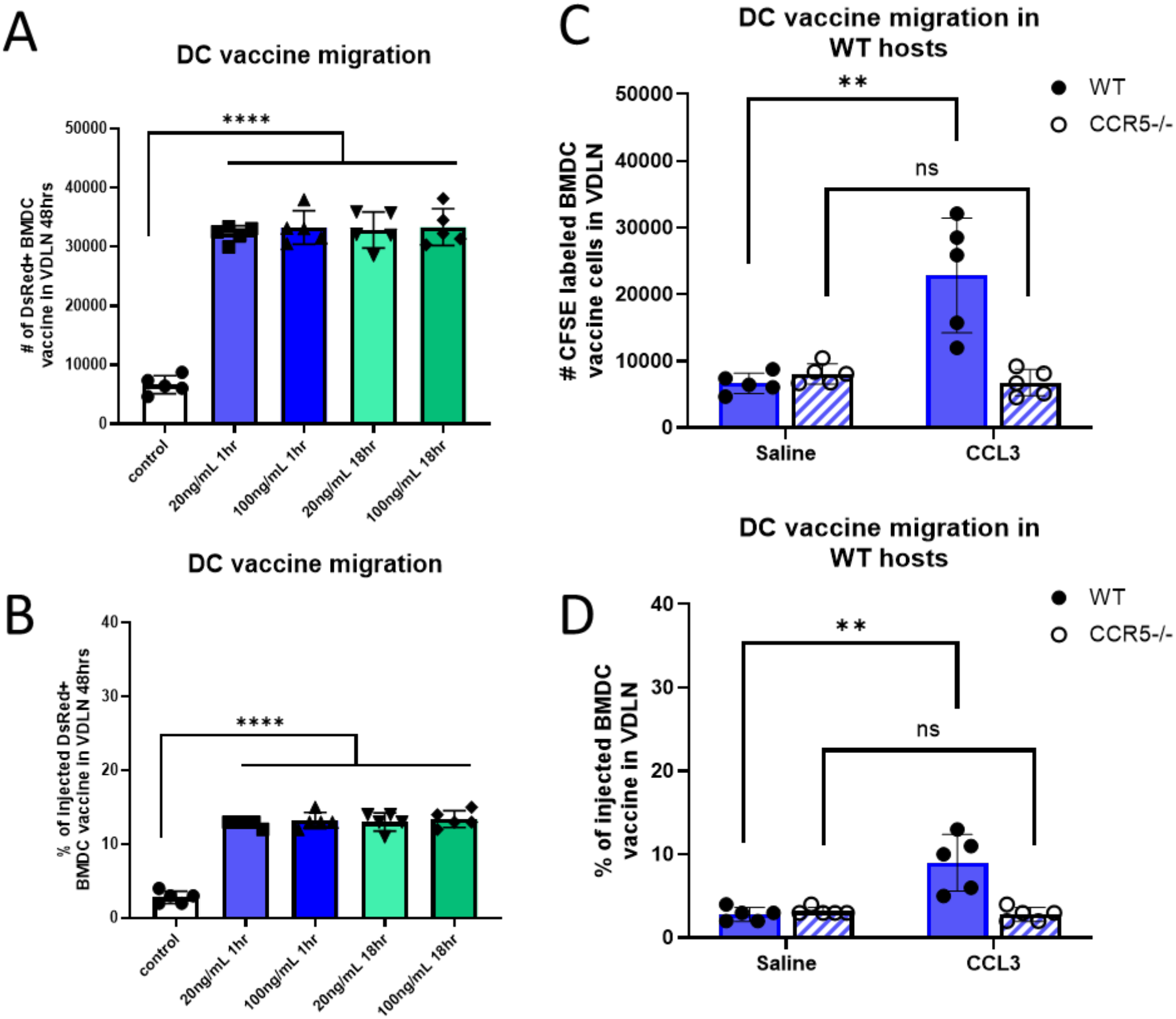
CCL3 treatment of DC vaccine increases migration to vaccine draining lymph node in CCR5 dependent manner. Bar graph showing *in vivo* BMDC vaccine migration to vaccine draining lymph node from one representative experiment (n=5) of two repeats increased A) number **** p<0.0001 and B) overall percent of injected vaccine **** p<0.0001 with CCL3 treatment in culture. Bar graph showing migration of CFSE labeled WT and CCR5^-/-^ BMDC vaccine to vaccine draining lymph node from one representative experiment (n=5) of two independent repeats C) in number ** p <0.001 and D) percent of injected vaccine ** p <0.001.

### *In vivo* Systemic CCL3 treatment increases DC vaccine migration to draining lymph node and generates more antigen-specific T cells

We next sought to improve migration of BMDC vaccine and endogenous DCs to the draining lymph nodes (DLN) by administering CCL3 to mice, rather than simply pre-exposing the BMDC to CCL3 *ex vivo*. By exposing the mouse to CCL3 we hypothesized there would be improved migration of the exogenous BMDC vaccine as well as endogenous DC populations. Our initial studies first evaluated local (Fig. 3A and B) versus systemic (Fig. 3C and D) administration of CCL3, as well as the optimal timing of administration (Fig. S2B). CCL3 delivered via a single local ID injection of 20 or 50µg at the vaccination site increased the migration of BMDC to VDLN compared to saline, but not to the same extent as observed with CCL3 pretreatment *ex vivo* (Fig. 3A and B) or previously established tetanus preconditioning (Fig. S2A). We then assessed systemic delivery of CCL3 with intravenous (IV) delivery either 12 hours prior to BMDC vaccination or at the time of vaccine administration (Fig. S2B). Even at lower doses, 2 and 10µg per mouse, CCL3 delivered via IV injection at the time of vaccination increased the number of exogenous DsRed BMDCs in the VDLN, while CCL3 given 12 hours prior did not (Fig. S2B). Based on these data we elected to administer IV CCL3 treatment at the time of BMDC vaccination. Single IV CCL3 treatment at increasing doses, 2, 10, 20 or 50µg CCL3 with DsRed BMDC vaccine increased DsRed cells in the VDLN. The highest dose, 50µg, achieved a similar number and percent of injected vaccine migrated to the VDLN as BMDC vaccines matured *ex vivo* with CCL3 (Fig. 3C and D). Migration with systemic CCL3 was found to be CCR5 dependent, as CCR5^-/-^ BMDCs administered with IV CCL3 migrate to similar levels to BMDCs given with IV saline (Fig. 3E and G). Increased BMDC vaccine with CCL3 treatment was confirmed to act through CCR5 on BMDCs as WT BMDCs showed increased migration to lymph nodes in both WT and CCR5^-/-^ hosts, while CCR5 deficient BMDCs did not have increased migration (Fig. 3E-H).

**Fig. 3:**
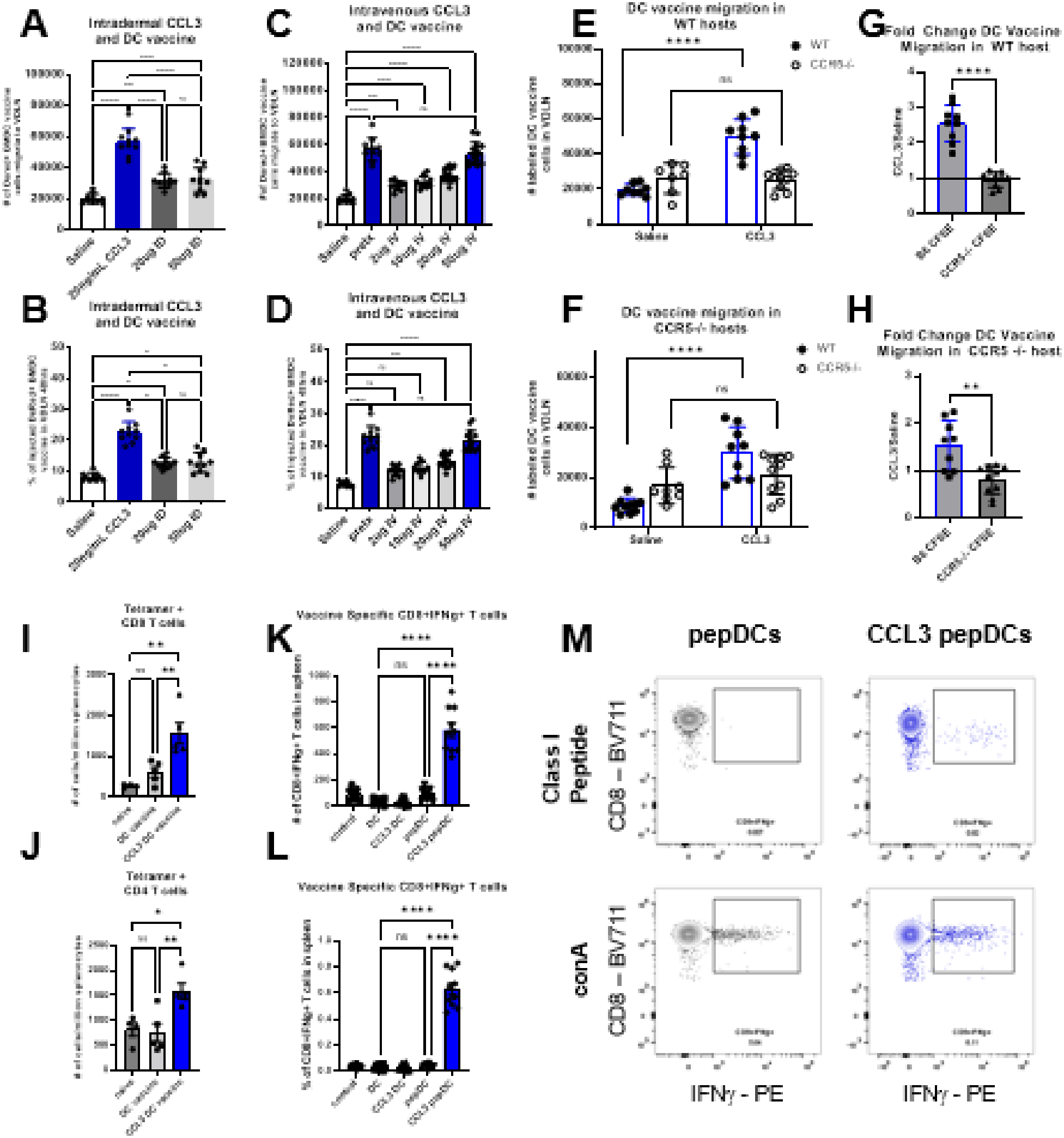
Systemic delivery of CCL3 increases vaccine migration to draining lymph node and generated vaccine specific T cell responses. A) bar graph showing changes in number of DsRed BMDC vaccine migration to vaccine draining lymph node following ID CCL3 treatment from two combined experiments n=10 total. Ordinary one-way ANOVA with TUKEY multiple comparisons. ** p =0.0016, *** p =0.0008, **** p<0.0001. B) bar graph showing changes in percent of injected DsRed BMDC vaccine migration to vaccine draining lymph node following ID CCL3 treatment from two combined experiments n=10 total. Kruskal-Wallis test with Dunn’s multiple comparisons. * p <0.05, **** p<0.0001. C) bar graph comparing number of migrated CCL3 treated (pretx) DsRed BMDC vaccines to DsRed BMDC vaccine in mice with saline IV or increasing doses of CCL3 IV two combined experiments (n=10). Ordinary one-way ANOVA with TUKEY multiple comparisons. ** p=0.0059, *** p=0.0004, **** p<0.0001. D) bar graph comparing percent of injected DsRed BMDCs treated with CCL3 (pretx) to DsRed BMDC vaccines in mice with saline IV or increasing doses of CCL3 IV from two combined experiments (n=10). Kruskal-Wallis test with Dunn’s multiple comparisons. ** p=0.0037, **** p<0.0001. E) bar graph showing changes in number of CFSE labeled WT C57Bl/6 or CCR5^-/-^ BMDC vaccine migrated to vaccine draining lymph node in wild type C57Bl/6 mice. Unpaired t-test between saline vs. systemic ccl3. **** p<0.0001. F) bar graph showing changes in number of CFSE labeled WT C57Bl/6 or CCR5^-/-^ BMDC vaccine migrated to vaccine draining lymph node in CCR5^-/-^ mice. Unpaired t-test between saline vs. systemic ccl3. **** p<0.0001. G) Fold change of increase in CFSE BMDC vaccine migration with CCL3 over saline control in wild type C57Bl/6 mice. Unpaired t-test between saline vs. systemic ccl3. **** p<0.0001. H) Fold change of increase in CFSE BMDC vaccine migration with CCL3 over saline control in CCR5^-/-^ mice. Unpaired t-test between saline vs. systemic CCL3. ** p=0.0018. I) Bar graph showing left CD3^+^ CD8^+^ tetramer+ [iTAg Tetramer/PE – H-2Kb OVA (SIINFEKL-257-264)] cells in spleens (=5) 7 days post OVAmRNA loaded BMDC vaccine with and without CCL3. Ordinary one-way ANOVA with TUKEY multiple comparisons. ** p <0.05 J) CD3^+^ CD4^+^ tetramer+ [T-Select I-Ab OVA (323–339)] cells in spleens 7 days post OVAmRNA loaded BMDC vaccine with and without CCL3. Ordinary one-way ANOVA with TUKEY multiple comparisons. * p=0.0174, ** p =0.0074. K) Bar graph highlighting difference in functional activation from two independent experiments n=10 total of CD3^+^CD8^+^ T cells isolated from spleen 7 days post ODC1 class I peptide loaded BMDC vaccine based on IFNγ intracellular flow staining after 6-hour stimulation with ODC1 peptide stimulation. Ordinary one-way ANOVA with TUKEY multiple comparisons. **** p<0.0001. L) Percent of CD8^+^IFNγ^+^ cells in spleen from 7 days following BMDC vaccination. Ordinary one-way ANOVA with TUKEY multiple comparisons. **** p<0.0001. M) Representative flow plots for IFNγ^+^ CD8 T cells left BMDC vaccine and right BMDC vaccine with CCL3.

We next evaluated the extent to which systemic CCL3 treatment could increase DC migration to other draining lymph nodes. We sought to specifically evaluate the cervical draining lymph nodes (CDLNs) as they are crucial in brain tumor antigen drainage, cross presentation, and generation of anti-tumor responses. To test this, we administered DsRed BMDCs into the brain followed by systemic CCL3 treatment (Fig. S2D). We found that 50µg IV CCL3 increased the migration of exogenous administered BMDC to the deep CDLNs (Fig. S2D) as well as enhanced the number of endogenous DCs found within the same lymph nodes (Fig. S2E). These data indicate that systemic IV CCL3 treatment can improve DC migration into the DLN regardless of the location of the vaccination and/or LN and DC origin.

To determine if the increased DC migration to DLN seen with systemic CCL3 treatment results in improved antigen-specific T cell responses, we administered BMDCs loaded with the model antigen Ovalbumin (OVA) or ODC1 epitope and quantified antigen-specific T cells using tetramer staining and intracellular cytokine staining. OVA-BMDC vaccine alone was unable to increase the number of OVA-specific CD8^+^ or CD4^+^ T cells in the spleens of vaccinated mice (Fig. 3I and J) compared to naïve mice. The addition of systemic CCL3 to vaccination markedly increased the number of both CD8^+^ and CD4^+^ OVA-specific T cells in spleens (Fig. 3I and J). CCL3 combined with ODC1-BMDC vaccine also increased the number of functional antigen-specific CD8^+^ T cells in spleen based on IFNγ cytokine secretion following stimulation with the MHC-I ODC1 peptide and subsequent intracellular flow cytometry staining (Fig. 3K-M).

### Systemic CCL3 treatment overcomes glioma-induced immune suppression and abrogates sequestration of T cells in bone marrow

While increased DC vaccine migration to VDLN has been correlated with longer progression free survival (PFS) and overall survival (OS) clinically, a major hurdle in immunotherapy success remains in the systemic immunosuppression generated by brain malignancies like glioblastoma. As mature and activated T cells are known to express receptors for CCL3, like CCR5, we sought to determine if our systemic CCL3 treatment could increase the level of circulating T cells. Our first step was to establish a treatment window in our mouse model of glioblastoma where the lymphocyte count is depleted systemically and significant T cell numbers are sequestered in the bone marrow. Mice bearing intracranial CT2A gliomas displayed decreased spleen size at 0.05g compared to 0.07g in naïve mice (Fig. S3A) at day 17 post tumor. The tumor-bearing mice also had increased numbers of CD3^+^ CD4/CD8 single positive T cells in bone marrow (Fig. S3B) by day 17 post-tumor implantation. The T cells sequestered in the bone marrow included tumor antigen-specific T cells (Fig. S3C and D) when using a TRP2 antigen-transfected CT2A tumor line that permits tetramer-labeling of TRP2-specific T cells. These antigen specific T cells are essential for tumor eradication and methods to improve recruitment systemically and into the tumor microenvironment (TME) are needed for immunotherapy success. We also determined that not only endogenous T cells, but also adoptively transferred T cells like CAR T cells, become sequestered within the bone marrow of tumor-bearing mice 24 hours post administration (Fig. S3E and F). Co-administration of systemic CCL3 alongside CAR T cell infusion was able to reduce the sequestration of tumor-specific CAR T cells from 1300 to only 300 CAR T cells per million bone marrow cells when administered with CCL3 (Fig. S3G and H). These data suggest potential therapeutic strategies to improve outcomes in systemically delivered T cell therapy.

Based on the timeline of systemic immune suppression in Supplemental Figure 3 and BMDC vaccination schedule we tested changes in lymphocyte counts with CCL3 treatment on days 7, 14, or 21. We found that a single dose of IV CCL3 on day 21, when bone marrow sequestration and splenic atrophy is established, was able to increase spleen weights (Fig. 4A) and reduce T cell counts in the bone marrow (Fig. 4B). Importantly, CCL3 administration in naïve mice did not increase spleen size (Fig. S4A). Notably, a single dose of CCL3 was not sufficient to increase T cell counts in the blood over untreated tumor-bearing mice, but two and three doses of CCL3 treatment restored T cell levels to those seen in naïve non-tumor control mice. Overall, three CCL3 treatments on days 7, 14, and 21 resulted in the most consistent reversal of splenic atrophy and bone marrow sequestration. This group also had the greatest increase in T cells in the blood, comparable to numbers found in naïve mice (Fig. 4C). Mice receiving CCL3 treatment on days 7, 14, and 21 and on days 14 and 21 had significantly more T cells in the brain suggesting improved trafficking to or in situ proliferation within the TME (Fig. 4D and S4H). Additionally, these groups had increased numbers of CD11c^+^ DCs in the brain TME (Fig. S4G).

**Fig. 4:**
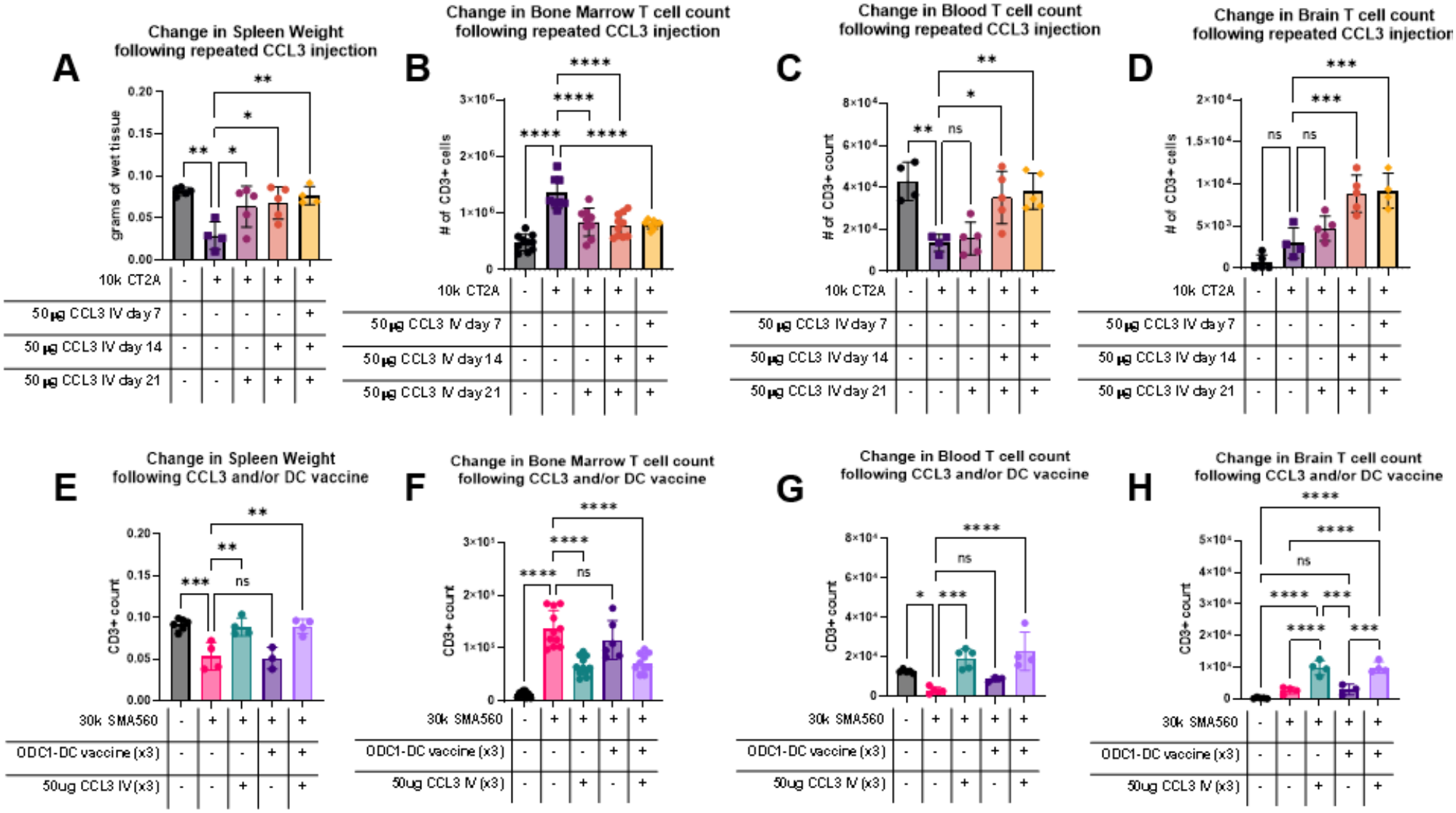
Systemic delivery of CCL3 overcomes T cell bone marrow sequestration and systemic lymphopenia with and without DC vaccination. Changes with systemic CCL3 treatment on days 7, 14, 21, vs. 14, and 21 vs. 21 (n=5 mice) in A) spleen weight increased with CCL3 treatment compared to non-treated tumor-bearing mice and to similar level to naïve mice. Normality determined by Shapiro-Wilk test, Ordinary One-way ANOVA with TUKEY multiple comparisons between all groups. ** p < 0.01 *p<0.05. B) CD4 or CD8 single positive CD3 T cells in bone marrow reduced with CCL3 treatment compared to untreated tumor-bearing mice: Normality determined by Shapiro-Wilk test, Ordinary One-way ANOVA with TUKEY multiple comparisons between all groups. **** p<0.0001 C) CD3 T cells in blood increased with CCL3 treatment on day 14, and 21 and 7, 14, and 21 compared to non-treated tumor-bearing mice. Single CCL3 treatment on day 21 did not elevate T cell count in blood, Data determined to be not normally distributed based on Shapiro-Wilk test (group 5 non-normally distributed). Kruskal-Wallis test with Dunn’s multiple comparisons between all groups. ** p < 0.01, * p < 0.05. D) CCL3 treatment on days 14 and 21 and 7, 14, and 21 increased CD3^+^ T cells in the brain TME. Normality determined by Shapiro-Wilk test, Ordinary One-way ANOVA with Tukey’s multiple comparisons. *** p <0.001. When combined with DC vaccination systemic CCL3 (no tumor n=5, tumor, tumor + CCL3, tumor + CCL3 + BMDC vaccine n=4, tumor + BMDC vaccine n=3) on day 7, 14, and 21 E) increased spleen weight in tumor-bearing mice. Normality determined by Shapiro-Wilk test, Ordinary One-way ANOVA with Tukey’s multiple comparisons. *** p<0.001, ** p<0.005. F) reduced T cells sequestered in bone marrow with CCL3 alone and when combined with BMDC vaccine. **** p<0.0001. G) increased T cells in blood with and without DC vaccine. Data determined to be normally distributed based on Shapiro-Wilk test. One-way ANOVA with Tukey’s multiple comparisons **** p<0.0001, *** p <0.001, * p< 0.05 H) increased T cells in brain TME with CCL3 alone and CCL3 with BMDC vaccine compared to naïve, non-treated tumor and BMDC vaccine alone. Data determined to be normally distributed based on Shapiro-Wilk test. One-way ANOVA with Tukey’s multiple comparisons **** p<0.0001, *** p <0.001.

These data were confirmed using an additional intracranial tumor model of SMA560 murine glioma. SMA560 tumors are immortalized murine gliomas that arose spontaneously in VMdK mice and express the immunogenic tumor antigen ODC1(28). We generated ODC1-BMDC vaccines and found that both systemic CCL3 alone and in combination with this BMDC vaccine increased spleen weight (Fig. 4E) and reduced the number of T cells in bone marrow (Fig. 4F), while ODC1-BMDC vaccine alone had no effect. Additionally, the three IV CCL3 on days 7, 14, and 21 in the SMA560-VMdK mouse model significantly increased T cells in blood compared to both untreated tumor-bearing mice and mice receiving a BMDC vaccine alone (Fig. 4G). Similar percentages of CD4 and CD8 T cells were found in the bone marrow (Fig. S4B) blood (Fig. S4C) of all tumor-bearing mice, suggesting that CCL3 impacts T cell subsets similarly. As in the CT2A tumor model, three treatments of CCL3 alone or in combination with ODC1-BMDC vaccine increased the number of T cells within the TME compared to naïve, untreated tumor-bearing mice, and mice treated with a BMDC vaccine alone (Fig. 4H).

### Systemic CCL3 combined with immunotherapy improves long-term survival in glioma models

With the observed reversal of T cell lymphopenia and sequestration in marrow, we examined whether systemic CCL3 monotherapy might extend survival in orthotopic glioma models (Fig. S4D and E). Weekly doses of IV 50µg of CCL3 on days 7, 14, and 21 did not extend survival in glioma models (SMA-560 or CT2A) regardless of whether tumors were implanted into wildtype or CCR5^-/-^ animals (Fig. S4F). While CCL3 monotherapy did not appear to impact survival, it was able to reverse hallmark features of glioma induced systemic immunosuppression. Therefore, we next evaluated the potential of CCL3 therapy to synergize with immunotherapy such as BMDC vaccines or checkpoint therapy. The combination of CCL3 and BMDC vaccine previously increased vaccine migration and increased systemic T cells. When applied to survival studies (Fig. 5A), this combination therapy translated into a survival benefit as 40–50% of mice with both GL261-OVA (Fig. 5B) and SMA560 (Fig. 5C) orthotopic gliomas.

**Fig. 5:**
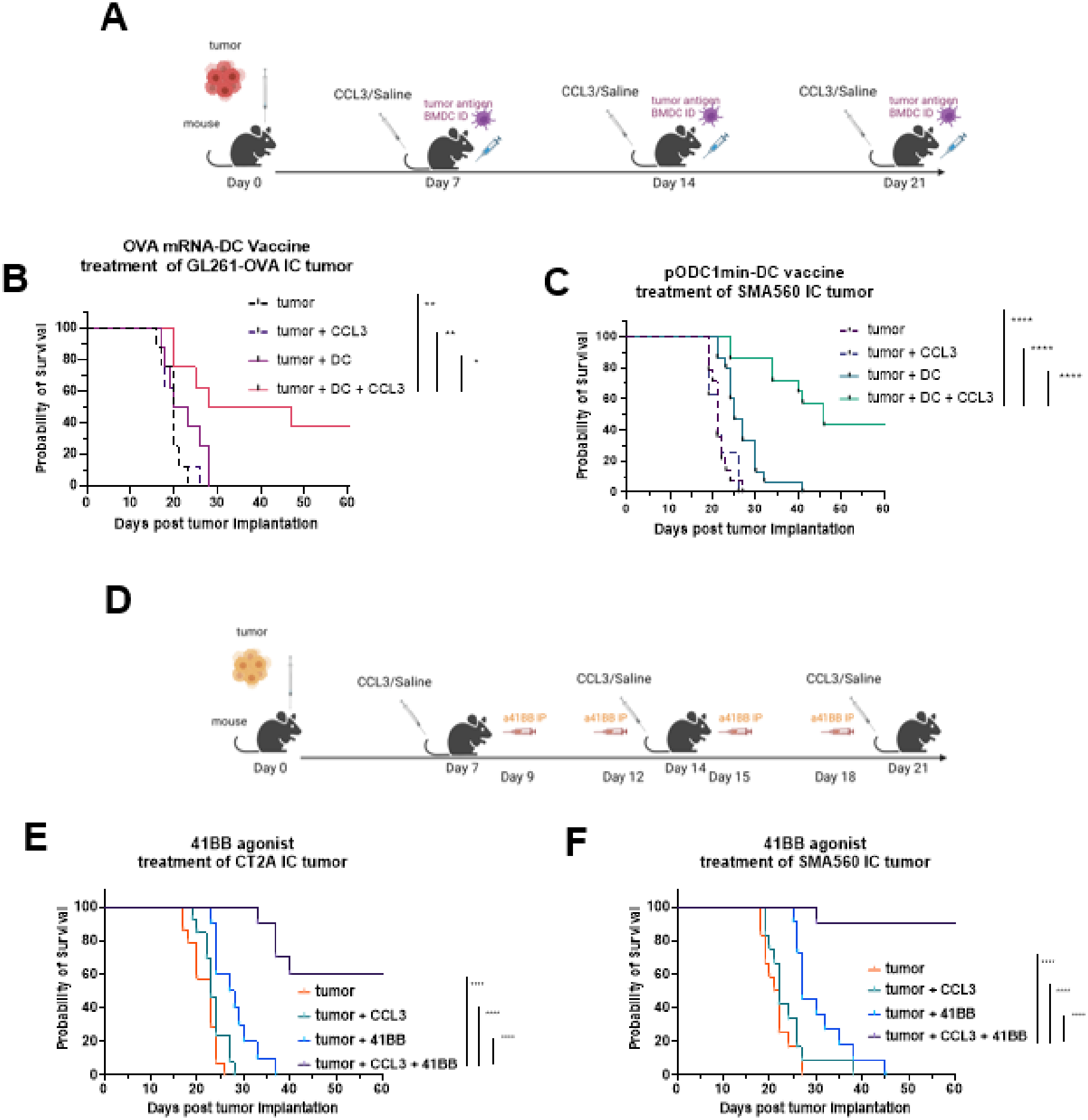
Systemic CCL3 enhances the efficacy of DC vaccination and 4-1BB agonism in established glioma. Kaplan Meier curves showing survival of A) mice treated with BMDC vaccine, CCL3, and combination according to timeline. B) GL261-OVA tumors (150,000 cells/mouse) treated with OVA mRNA-loaded BMDC vaccine, CCL3, or the combination. Combined data from two independent experiments (n=8/group). Survival differed significantly among groups by Mantel–Cox log-rank test (χ²=13.37, df=3, p=0.0039). Pairwise log-rank comparisons: tumor vs. DC + CCL3, p=0.0019; CCL3 vs. DC + CCL3, p=0.0034; DC vs. DC + CCL3, p=0.0257. Combination treatment resulted in 37.5% long-term survival. C) SMA560 tumors (30,000 cells/mouse) treated with ODC1 peptide-loaded BMDC vaccine, CCL3, or the combination. Survival differed significantly among groups by Mantel–Cox log-rank test (χ²=46.35, df=3, p<0.0001). Pairwise comparisons of combination treatment with tumor alone, CCL3 alone, and DC vaccine alone were all p<0.0001. Combination treatment resulted in 42.9% long-term survival. D) Schematic of mice implanted with intracranial glioma and treatment schedule for CCL3 and immune checkpoint a41BB. E) CT2A tumors (10,000 cells/mouse) treated with CCL3, 4-1BB agonist, or the combination. Survival differed significantly among groups by Mantel–Cox log-rank test (χ²=43.60, df=3, p<0.0001). Combination treatment significantly improved survival compared with tumor alone, CCL3 alone, and 4-1BB alone (all p<0.0001) and resulted in 60% long-term survival. F) SMA560 tumors (30,000 cells/mouse) treated with CCL3, 4-1BB agonist, or the combination. Survival differed significantly among groups by Mantel–Cox log-rank test (χ²=41.49, df=3, p<0.0001). Combination treatment significantly improved survival compared with tumor alone, CCL3 alone, and 4-1BB alone (all p<0.0001) and resulted in 90% long-term survival.

Intrigued, we also examined the combination of systemic CCL3 with immune checkpoint blockade (anti-PD1). For these experiments, we returned to the CT2A model, as it is traditionally resistant to PD1 blockade, much as human glioma. While exhausted PD1^+^ T cells are present in relatively high numbers within the CT2A TME CCL3 administration did not substantially impact their presence (Fig. S4H and I) or provide a survival benefit to anti-PD-1 therapy (Fig. S4J). For these experiments, we employed both CT2A and SMA560 glioma models (Fig. 5D), neither of which is typically sensitive to 4-1BB agonism alone(29). 4-1BB monotherapy modestly prolonged survival but did not generate long-term survivors, whereas CCL3 monotherapy did not improve survival. In contrast, combined CCL3 and 4-1BB treatment produced 60% and 90% long-term survival in the CT2A and SMA560 models, respectively (Fig. 5E and F).

## DISCUSSION

There remains a huge unmet need to develop efficacious therapies for patients with glioblastoma. These patients suffer from a grim prognosis with limited potential for successful immune-based therapies. Our study expands on findings from multiple DC vaccine-based clinical trials to elucidate potential mechanisms of improved therapeutic outcome with combination therapy of inflammatory chemokine CCL3 and immunotherapy.

Our preclinical assessments detailed in this study examined the interplay between the chemokine CCL3 and clinically relevant immunotherapy, such as dendritic cell (DC) vaccination and immune checkpoint, in the context of glioblastoma, a highly aggressive brain tumor. The investigation unfolds in a series of *in vitro* and *in vivo* experiments. In our *in vitro* transwell assays, we sought to elucidate how CCL3 influences the migration of BMDCs, pivotal players in orchestrating immune responses, particularly towards CCL19, a chemokine secreted by lymph nodes. We have made a number of key observations. First, BMDCs treated with CCL3 exhibited a statistically significant propensity for migration towards CCL19, underscoring the significance of CCL3 in facilitating DC trafficking, a crucial aspect of effective immune surveillance and response. Second in the *in vivo* mouse models we examined the translational relevance of our observations by investigating the migratory behavior of BMDC vaccines under various experimental conditions, including different routes, timing, and doses of CCL3 administration.

Investigating the immunological ramifications, we examined the impact of CCL3 on T cell responses, a critical component in anti-tumor immunity. Notably, systemic administration of CCL3 engendered a robust expansion of antigen-specific CD8 and CD4 T cell populations, accompanied by heightened levels of IFN gamma secretion—a hallmark of T cell activation and effector function. Previous studies have highlighted the ability of CCL3 to recruit cells into the tumor microenvironment by implanting tumor cells engineered to secrete the protein(30). This group focused studies on colon cancer and found increased infiltration of DCs and natural killer (NK) cells in tumors secreting CCL3 compared to non-engineered T cells. These studies also demonstrated improved control of tumor growth around CCL3 secreting tumors which depended on CD8 T cells. An additional study from *Allen et al.* highlights the ability of local CCL3 within the tumor microenvironment to improve immune priming in draining lymph organs(31). This may lead to increased development of heterogenous antigen specific T cells. While our delivery route being systemic infusion differs from the local expression of CCL3 in these studies, we also saw increased infiltration of DCs and T cells into orthotopic glioma. This highlights the potential for CCL3 to be used as a therapeutic treatment to improve immune infiltration into tissue. These data also suggest that CCL3 exposure may initiate a cascade of changes or activation in the immune cell and not solely be functioning as a chemotactic agent. Furthermore, tumor cells are known to express CCL3 receptors and increase proliferation, migration and invasion through the CCL3-CCR5 signaling axis(32, 33). Our systemic delivery of CCL3 can bypass this potential detrimental interaction by conditioning the peripheral immune response to better respond to immunotherapy.

As CCL3 is known to recruit T cells(19, 34), we were interested in determining if systemic treatment would be able to recruit or recover lost T cells in the brain tumor setting. Other groups have completed elegant experiments to determine potential driving forces behind the reduction in overall systemic T cell counts in patients with brain tumors and other brain malignancies (25, 35–38). These groups have highlighted specific factors which may govern the loss of T cell counts with intracranial disease. Additional studies have highlighted mechanisms which may result in T cells being trapped or “sequestered” in bone marrow of patients and mice with glioma(26). These studies specifically discuss the role of S1P1 on T cells and the ability of these cells to traffic out of the bone marrow. Our studies do not focus specifically on expression of S1P1 but do find similar findings with elevated T cell counts in bone marrow of mice with late-stage intracranial disease which systemic CCL3 treatment is able to reverse even at the late stage of tumor development (day 21 post tumor implantation).

Previous studies focusing on hematological malignancies(39) as well as breast cancer(40–42), have characterized the myelosuppressive activity of CCL3 and the non-aggregating variant BB-10010. Data from both mice and patients in these studies show a reversible effect of CCL3 treatment to decrease the frequency of myeloid progenitor cells but not reduce overall cellularity in the bone marrow. Full characterization of the hematopoietic stem cell niche in bone marrow was out of the scope of this study, but the previously reported data suggests an increase in potential T cell numbers and benefit to adaptive immune responses with CCL3 treatment. The mutant CCL3 variant BB-10010 has been used in phase I and II clinical trials in the past in attempts to recover lymphocyte counts following high dose chemotherapy. These results did not show enhanced recovery with administration of 10 or 100 μg/kg/day of BB-10010 but also did not show any signs of toxicity(43–45).

While CCL3 alone failed to confer a survival advantage in our studies, its synergistic effect with DC vaccination elicited an improvement in survival outcomes, underscoring the therapeutic potential of combinatorial immunotherapy strategies. Moreover, the addition of a T cell activation agonistic antibody, 4-1BB, further potentiated this effect. In summary, this study unveils CCL3 as a pivotal orchestrator of anti-tumor immune responses in glioblastoma, offering prospects for the development of innovative immunotherapeutic interventions aimed at harnessing the immune system to combat this malignancy. The differential effects of CCL3 on anti-PD-1 and 4-1BB therapy suggest that increasing systemic T-cell availability alone is insufficient to overcome all mechanisms of glioma immune resistance. Rather, mobilized T cells may require additional costimulatory signaling to achieve effective antitumor activity. This distinction may help identify immunotherapies most likely to benefit from strategies that reverse systemic T-cell sequestration.

Several limitations should be considered. Although our data identify CCR5-dependent effects of CCL3 on DC migration and demonstrate redistribution of T cells from bone marrow to peripheral blood and brain, these studies do not fully distinguish direct chemotactic mobilization from changes in T-cell survival or proliferation. In addition, formal toxicology studies were not performed, and the bulk RNA-sequencing analyses were exploratory and based on processed data from a limited number of BMDC preparations. Finally, although therapeutic benefit was reproduced across multiple orthotopic glioma models, the mechanisms underlying the differential efficacy of CCL3 combined with anti-PD-1 versus 4-1BB agonism require further investigation.

## METHODS

### Bone marrow–derived dendritic cell (BMDC) culture, vaccine generation, characterization, and in vitro studies

BMDC vaccines were generated as previously described (17, 46, 47). Briefly, bone marrow was isolated from the long bones and sternums of 5-week-old donor mice. BMDCs were generated from C57BL/6J, B6.Cg-Tg(CAG-DsRed*MST)1Nagy/J (DsRed), CCR5−/−, or VMdK mice, as appropriate for each experiment, and donor mice were sex-matched to recipients. Both male and female mice were used.

BMDCs were differentiated for 7 days in complete DC medium consisting of RPMI 1640 supplemented with 5% fetal calf serum, 1× penicillin/streptomycin, approximately 0.7 mM supplemental L-glutamine, 55 µM β-mercaptoethanol, 1 mM sodium pyruvate, 1× non-essential amino acids, 10 mM HEPES, 20ng/mL GM-CSF, and 20ng/mL IL-4. Medium was changed and fresh growth factors were added on day 4. On day 7, BMDCs were loaded with the indicated antigen using OVA mRNA or ODC1 peptide, as appropriate for the experiment, to generate antigen-loaded vaccines.

Following vaccine generation and CCL3 treatment, BMDCs were characterized by flow cytometry using a viability dye and antibodies against CD11c, CD11b, CD80, CD86, MHC class II (I-A^b), CD40, CD8α, and CD103. CD3 and CD19 were included in a dump channel to exclude contaminating T and B cells. Samples were acquired on a 3-laser BD LSRFortessa flow cytometer.

BMDC migration was assessed using a transwell assay containing 5-µm-pore membranes. A total of 100,000 BMDCs were placed in the upper chamber, with 500ng/mL CCL19 in the lower chamber as the chemoattractant. Cells were allowed to migrate for 6 hours, after which migrated cells in the lower chamber were quantified.

### Bulk RNA sequencing and differential-expression analysis

RNA sequencing was performed by Azenta/GENEWIZ on four independent saline-treated and four CCL3-treated BMDC preparations. RNA was extracted from frozen cell pellets, and poly(A)-selected RNA libraries were prepared for Illumina sequencing. Libraries were sequenced using 150-bp paired-end reads. Quality control, read trimming, mapping, and differential gene-expression analysis were performed by Azenta/GENEWIZ using their standard RNA-sequencing analysis pipeline. Processed differential-expression results provided by Azenta/GENEWIZ were used for downstream analysis and visualization.

### Animal studies

All animal experiments were performed under a Duke University Institutional Animal Care and Use Committee (IACUC)-approved protocol (A283-15-11). Six- to ten-week-old C57BL/6J (000664), B6.Cg-Tg(CAG-DsRed*MST)1Nagy/J (DsRed; 006051), and CD45.1 congenic B6.SJL-Ptprca Pepcb/BoyJ mice (002014) were purchased from The Jackson Laboratory. CCR5−/− mice (005427) and VMdK mice were maintained in an in-house breeding colony. Animals were housed in a temperature- and humidity-controlled, pathogen-free facility under a 12-hour light/dark cycle at the Duke Cancer Center Isolation Facility. Animal welfare was monitored by study investigators and facility staff in accordance with IACUC protocols. Animal studies are reported in accordance with the ARRIVE 2.0 guidelines. No animals or data points were excluded from analysis except according to prospectively defined humane endpoint criteria.

### BMDC vaccination and in vivo BMDC migration

Mice were anesthetized with isoflurane and vaccinated intradermally in the left and right groin with antigen-loaded BMDCs suspended in sterile PBS at a concentration of 10e6 cells per mL. Mice were injected with 50µL per side for a total of 100µL per mouse.

For BMDC migration studies, DsRed-expressing BMDCs or CFSE-labeled WT and CCR5−/− BMDCs were administered intradermally, and vaccine-draining inguinal lymph nodes were harvested 48 hours after vaccination. Migrated vaccine-derived BMDCs were quantified by flow cytometry based on DsRed or CFSE labeling. For experiments assessing migration from the CNS, DsRed BMDCs were administered intracranially and deep cervical draining lymph nodes were harvested 48 hours later for quantification of exogenous BMDCs and endogenous CD11c+ DCs.

### Intracranial tumor implantation

Intracranial tumors were established as previously described (48). Briefly, tumor cells in logarithmic growth were harvested following incubation with 0.05% trypsin-EDTA (Gibco, 25300-054) for 5 minutes. Cells were counted and suspended in sterile PBS (Gibco, 10010-023) at concentrations of 4 × 10^6 cells/mL for CT2A, 12 × 10^6 cells/mL for SMA560, or 60 × 10^6 cells/mL for GL261-OVA. Cell suspensions were mixed 1:1 with 10% methylcellulose (Sigma, M-0512), yielding final inocula of 10,000 CT2A, 30,000 SMA560, or 150,000 GL261-OVA cells in a 5-µL injection volume.

The tumor suspension was loaded into a 250-µL Hamilton syringe (Hamilton, 81120) fitted with a 25-gauge needle. Mice were anesthetized with isoflurane and positioned in a stereotactic frame. After sterilization of the scalp and a midline incision to expose bregma, the needle was positioned 2 mm lateral to bregma and advanced 5 mm below the skull surface. The needle was retracted 1 mm to create an injection pocket, and 5 µL of tumor-cell suspension was infused at 1.2µL/minute. Following injection, the suspension was allowed to settle for 30 seconds. The needle was withdrawn 1 mm and held for an additional 15 seconds before removal. The burr hole was sealed with bone wax, and the incision was closed with surgical staples. Mice were allowed to recover under a warming lamp and were randomized before treatment.

### Systemic CCL3 and antibody immunotherapy

Carrier-free recombinant murine CCL3 was purchased from R&D Systems (450-MA/CF MTO) and diluted in sterile PBS. Depending on the experiment, CCL3 was administered at doses ranging from 2 to 50 µg per mouse. For therapeutic studies evaluating reversal of systemic immunosuppression and survival, 50 µg CCL3 was administered intravenously on days 7, 14, and 21 after tumor implantation unless otherwise indicated. Lower doses and alternative treatment schedules used for BMDC migration studies are specified in the corresponding figure legends.

The 4-1BB agonist antibody (clone LOB12.3; Bio X Cell, BP0169) and anti-PD-1 antibody (clone 29F.1A12; Bio X Cell, BE0273) were administered intraperitoneally at 200 µg in 200 µL sterile PBS on days 9, 12, 15, and 18 after tumor implantation, as previously described(48).

### EGFRvIII CAR-T cell generation and adoptive transfer

Murine EGFRvIII-specific CAR-T cells were generated as previously described(49). Briefly, a third-generation EGFRvIII-specific CAR encoded in an MSGV1 retroviral backbone was used. The CAR contained an mAb139-derived EGFRvIII-specific single-chain variable fragment (scFv), a CD8α hinge and transmembrane domain, and intracellular CD28, 4-1BB, and CD3ζ signaling domains. Retroviral supernatant was generated by co-transfection of HEK293T cells with the CAR plasmid and pCL-Eco packaging plasmid. Murine splenocytes were activated with 2 µg/mL concanavalin A and 50 IU/mL recombinant murine IL-2 for 48 hours, followed by retroviral transduction on Retronectin-coated plates by spinoculation (2,000 × *g*, 90 minutes, 32°C). Transduced cells were expanded for 7 days in RPMI 1640 supplemented with 10% FBS and 50 IU/mL IL-2.

For T-cell sequestration experiments, EGFRvIII CAR-T cells were administered systemically to CT2A-bearing mice on day 18 after tumor implantation, with or without concurrent intravenous CCL3 treatment. EGFRvIII CAR-T cells were prepared at 10e6 cells/mL in sterile PBS, and 100 µL (1e6 cells) was administered intravenously per mouse. Bone marrow was harvested 24 hours after CAR-T-cell administration, and transferred CAR-T cells were quantified by flow cytometry using CD3 and the congenic CD45.1 marker.

### Tissue harvest

Procedures for tissue processing and flow cytometry are based on our previously published protocols(50). *Inguinal Lymph Nodes:* BMDC vaccine migration was quantified in the inguinal lymph nodes. These were removed and torn with forceps to release cells before incubation at 37°C in digestion buffer of Collagenase A and DNase I for 15 minutes. Lymph node digestion is required for the release of larger cells like DCs. *Blood*: Collection of blood was performed either via retro-orbital eye bleeds or cardiac puncture prior to perfusion and added to EDTA tubes to pellet. Plasma supernatant was removed and pellet resuspended in 1mL ACK lysis buffer (Quality Biological, 118-156-101) for 2 min. *Brain*: Whole brains were collected and tumor weight determined by subtracting non-tumor bearing hemisphere from tumor hemisphere. After the tumor-bearing right hemisphere was weighed the tissue was homogenized in cold RPMI 1640 using a dounce tissue homogenizer (Wheaton, 62400-620) to generate a single cell suspension following 5-10 strokes with a loose-fitting A-sized pestle. Single cell suspensions were filtered through a 70µm strainer and stored on ice. Myelin was removed from brain tissue by 30 minutes of centrifugation at 500xg with 30% Percoll (Sigma Aldrich, P1644) with no brake. After long centrifuge, the myelin layer was carefully aspirated, and the remaining cell pellet was checked to confirm proper perfusion and resuspended in 5mL cold PBS to count. *Bone marrow:* Bone marrow analyzed in these studies was collected from femurs. Femurs were removed from mice and bone marrow removed by centrifugation at 10,000xg for 30 seconds. After centrifugation, cells were re-suspended in 1mL ACK lysis buffer for 2 minutes before neutralization. *Spleen:* Spleen was removed and dissociated in 2mL RPMI in a 6 well plate with the back of a 5mL syringe. After dissociation the cell suspension was passed through a 70µm cell strainer into a 50mL conical tube. The 6 well plate and 70µm strainer were then rinsed with 2mL cold RPMI to create single cell suspensions. Cells were pelleted for 5 minutes at 500xg at 4°C and pellets resuspended in 5mL ACK lysis buffer for 2 minutes before neutralization with 10mL PBS.

### Flow cytometry and intracellular cytokine staining

Flow cytometry was performed on a 3-laser BD LSRFortessa. For functional T-cell analyses, cells were stained with a viability dye and antibodies against CD3, CD4, CD8α, IFNγ, TNFα, IL-2, MIP-1α/CCL3, and CD107a. CD45R and MHC class II were included as dump-channel markers. CD107a antibody was added during antigen stimulation, and intracellular cytokine staining was performed following stimulation as described for the individual experiments. For assessment of vaccine-induced functional responses, splenocytes were restimulated with the cognate ODC1 peptide for 6 hours before intracellular cytokine staining. Functional antigen-specific CD8+ T cells were quantified based on IFNγ production.

### Tetramer staining

OVA specific T cells were determined by flow cytometry with CD4 (T-Select I-Ab OVA 323-339 Tetramer-APCTS-M710-2, TS-M710-2, MBL International Corporation) and CD8 (iTAg Tetramer/PE – H-2Kb OVA (SIINFEKL-257-264), TB-5001-1, MBL International Corporation). Localization of tumor antigen specific T cells was determined by flow cytometry with Trp-2 tetramer (H-2Kb TRP-2 Tetramer-SVYDFFVWL-BV421, MBL International Corporation) in CT2A-Trp2 engineered cell lines.

### Statistical analysis

All statistical analyses were performed using GraphPad Prism version 10. Normality of data in Figures 1–4 and Supplementary Figures 1–4 was assessed using the Shapiro–Wilk test and inspection of Q–Q plots. Normally distributed data involving more than two groups were analyzed using ordinary one-way ANOVA with Tukey’s multiple-comparisons test. Two-group comparisons were analyzed using two-sided unpaired *t*-tests, with paired *t*-tests used for matched samples. Non-normally distributed data involving multiple groups were analyzed using the Kruskal–Wallis test with Dunn’s multiple-comparisons test.

Survival distributions were estimated using the Kaplan–Meier method and compared using Mantel–Cox log-rank tests. Multi-group survival analyses were first assessed using an overall log-rank test followed, where applicable, by prespecified pairwise comparisons of combination therapy with the indicated control and monotherapy groups. Animals alive at the predefined study endpoint were right-censored at the time of last observation. Statistical tests, sample sizes, and individual comparisons are specified in the corresponding figure legends. All tests were two-sided, and *p*<0.05 was considered statistically significant.

### Data Availability

Processed bulk RNA-sequencing data, including per-sample expression values and differential-expression statistics, are provided as Supplementary Data. Additional data generated in this study are available from the corresponding author upon reasonable request.

## Author contributions

Development of ideas and experiments: KMH and JHS

Completion of or assistance with experiments: KMH, EC, MJ, SLC, SS, EM, and DH

Analysis and interpretation of results: KMH

Funding support: KB, JHS

All authors reviewed manuscript and provided edits

## Acknowledgement

Biorender used for graphical representation.

## Funding

CCL3 R01 2015 (R01NS099463) and 2023 (R01-CA289789)

Viral Oncology T32 (T32CA009111)

