## Supplemental Figure 1 for "CCL3 Therapy Boosts Immunotherapy Efficacy Against Glioma through Increased Systemic T-cell Numbers"

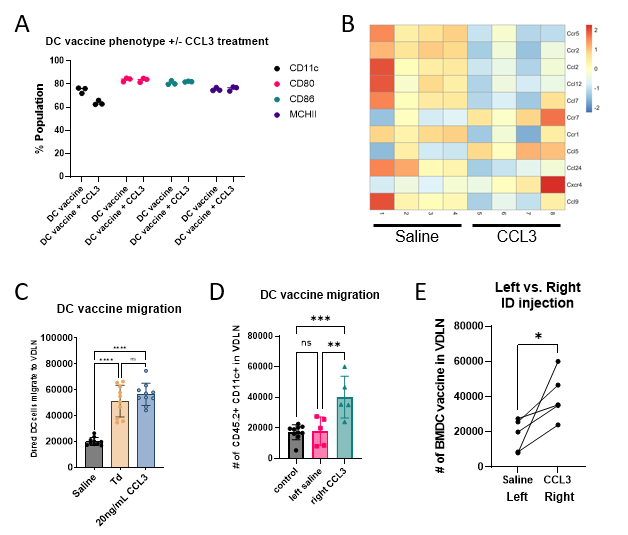

**Supplemental Fig. 1: CCL3 treatment *in vitro* induced changes in BMDC vaccine**. A) No significant differences in percent BMDC vaccine positive for activation markers CD11c, CD80, CD86 and MHCII following CCL3 treatment by flow cytometry from n=3 BMDC vaccine preparations. B) Bulk RNA sequencing reveals subtle differences in chemokine and chemokine receptors in 4 separate BMDC vaccine preparations treated with CCL3 or sterile saline. Heatmap generated using pheatmap package in R and only using DEG with significant adjusted p values. C) CCL3 treatment for one hour *in vitro* leads to similar *in vivo* BMDC vaccine migration as previously used Td-preconditioning in two independent experiments n=10 total. **** p<0.0001 and D) bar chart comparing migration of saline (left side) and CCL3 (right side) matured BMDCs injected in the same mouse, n=5. Ordinary one-way ANOVA with Tukey multiple comparisons ** p =0.0024, *** p= 0.0005 and E) line plot matched within the same mouse between saline and CCL3 matured BMDCs administer in the left and right groin respectively, n=5 paired t-test * p <0.05.
