## Supplemental Figure 2 for "CCL3 Therapy Boosts Immunotherapy Efficacy Against Glioma through Increased Systemic T-cell Numbers"

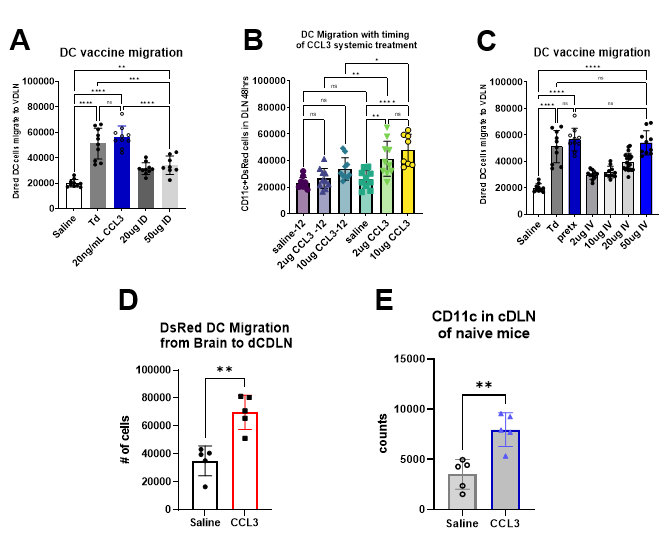

**Supplemental Fig. 2: Local (intradermal) and systemic (intravenous) delivery of CCL3 increased BMDC vaccine migration to VDLN.** A) ID CCL3 treatment with the DC vaccine increased migration compared to saline but was lower than Td-preconditioning and *ex vivo* CCL3 treatment. Two independent experiments, n=10 total. Ordinary one-way ANOVA with Tukey multiple comparisons ** p = 0.0063, *** p = 0.0009, **** p <0.0001. B) IV CCL3 treatment at 2 and 10ug per mouse increased BMDC vaccine migration to VDLN when given at the time of vaccination but not when administered 12 hours before. Two combined experiments, n=10 total. Ordinary one-way ANOVA with Tukey multiple comparisons * p=0.0187, ** p =0.0071, *** p=0.0005, **** p <0.0001. C) Dose response of IV CCL3 with 50μg leading to increased BMDC vaccine migration similar to Td-preconditioning and CCL3 *ex vivo* treatment (pretx), two combined independent experiments n=10 total. Ordinary one-way ANOVA with Tukey multiple comparisons. **** p <0.0001. D) Bar graph showing DsRed BMDC vaccine migration from brain to cervical draining lymph node 48 hours following intracranial injection (n=5). Unpaired t-test. ** p= 0.01. E) bar graph showing increased endogenous CD11c^+^ DC counts in cervical draining lymph node 48 hours following systemic CCL3 treatment (n=5). Unpaired t-test. ** p=0.0021.
