## Supplemental Figure 3 for "CCL3 Therapy Boosts Immunotherapy Efficacy Against Glioma through Increased Systemic T-cell Numbers"

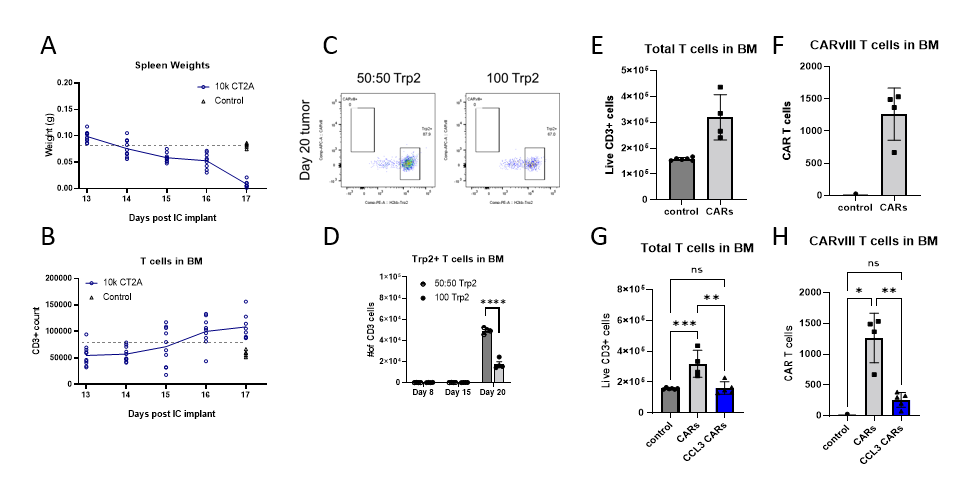

**Supplemental Fig. 3: Characterization of T cell lymphopenia and sequestration in orthotopic glioma model.** A) Line plot tracking changes in spleen weights overtime of tumor progression compared to naïve mice and B) number of CD4/CD8 single positive CD3 T cells in bone marrow. C) Representative tetramer staining of TRP2^+^ antigen specific T cells in bone marrow. D) Bar plot highlighting elevated TRP2^+^ CD3^+^ T cells in bone marrow of mice with 100% CT2A-TRP2 tumor and 50% CT2A-TRP2: 50% CT2A tumor on day 20 post tumor implantations. Unpaired t-test **** p<0.0001. Elevated numbers of T cells were not limited to endogenous cells as seen in E) bar plot showing increased overall CD3^+^ T cells in bone marrow of mice with CT2A tumor and activated CAR T cells delivered systemically on day 18 of tumor and harvested 24 hours after infusion. Unpaired t-test ** p=0.0016 F) bar plot showing CD3^+^ CD45.1^+^ CAR T cells in bone marrow 24hours after systemic infusion in mice with CT2A tumor,. Unpaired t-test *** p =0.0008. CAR T cells co-administration with 50µg CCL3 reduced sequestration. G) Bar plot showing changes in overall number of sequestered CD3^+^ T cells. Ordinary one-way ANOVA with TUKEY multiple comparisons ** p=0.0013, *** p=0.0008 and H) bar plot showing changes in number of CD3+ CD45.1+ CAR T cells in the bone marrow of tumor-bearing mice on day 19. Ordinary one-way ANOVA with TUKEY multiple comparisons. *** p=0.0002, **** p<0.0001.
