## Supplemental Figure 4 for "CCL3 Therapy Boosts Immunotherapy Efficacy Against Glioma through Increased Systemic T-cell Numbers"

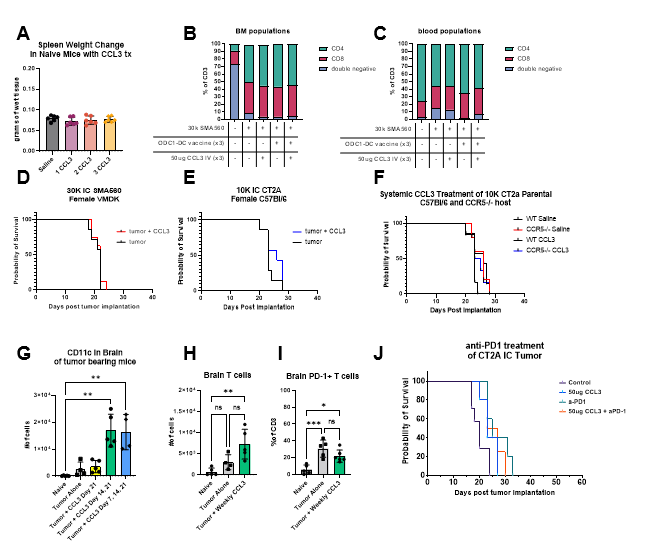

**Supplemental Fig. 4: CCL3 monotherapy does not extend survival but does change immune cells in TME.**

A) CCL3 treatment did not alter spleen weight with 1, 2 or 3 doses (n=5). Tumor-bearing mice (no tumor n=5, tumor, tumor + CCL3, tumor + CCL3 + BMDC vaccine n=4, tumor + BMDC vaccine n=3) have similar numbers of CD4 and CD8 T cells in B) bone marrow and C) blood and this is not significantly altered with CCL3 treatment or BMDC vaccination. D) Kaplan–Meier survival of SMA560-bearing VMdK mice treated with saline or systemic CCL3. Survival did not differ significantly between groups by Mantel–Cox log-rank test (χ² = 0.3920, df = 1, p = 0.5312; tumor n=7, tumor + CCL3 n=8).E) Kaplan–Meier survival of CT2A-bearing C57BL/6 mice treated with saline or systemic CCL3. Survival did not differ significantly between groups by Mantel–Cox log-rank test (χ² = 1.294, df = 1, p = 0.2553; n=7/group). and F) Kaplan–Meier survival of CT2A-bearing WT and CCR5−/− mice treated with saline or systemic CCL3. No significant difference in survival was observed among the four groups by overall Mantel–Cox log-rank test (χ² = 4.392, df = 3, p = 0.2221; WT saline n=6, CCR5−/− saline n=5, WT CCL3 n=7, CCR5−/− CCL3 n=6). G) CCL3 treatment on day 7, 14 and 21 as well as 14 and 21 increased CD11c DCs in brain TME (n=5) ** p<0.001, H) increased T cells in brain TME after weekly CCL3 treatment (n=5) ** p < 0.001, I) higher number of T cells in brain TME are PD-1+ and similar between tumor alone and weekly CCL3 (n=5) * p< 0.05, ***p<0.001. J) Kaplan–Meier survival of CT2A-bearing mice (n=5) treated with CCL3, anti-PD-1, or the combination. Survival differed significantly among groups by overall Mantel–Cox log-rank test (χ² = 10.78, df = 3, p = 0.0130); however, combination CCL3 + anti-PD-1 did not significantly improve survival compared with control, C
